# A high-quality genome resource from the KASPAH *Klebsiella pneumoniae* species complex collection

**DOI:** 10.64898/2026.12.07.771855

**Authors:** K. Ciuchciński, A. Klajmon, A. Otwinowska, J. Malerczyk, J. Leconte, L. M. Judd, A. Jenney, B. Maciejewska, Z. Drulis-Kawa, A. Jarosz, K. E. Holt, R.J. Mostowy

## Abstract

The *Klebsiella pneumoniae* species complex (KpSC) is a leading cause of multidrug-resistant clinical infections, driven largely by mobile genetic elements that are difficult to resolve using short-read sequencing alone. Here we present a highly contiguous genome resource of 296 KpSC isolates (clinical and carriage) from Melbourne, Australia, sequenced with paired Oxford Nanopore Technologies (ONT) and Illumina reads. Each isolate was processed through a uniform pipeline to produce a Nanopore-only, an Illumina-only and a polished hybrid assembly. We systematically checked agreement between the two platforms and screened for contamination, resequencing 21 isolates and remediating nine flagged libraries; two isolates that could not be verified were excluded. All 296 hybrid assemblies resolved to a single chromosomal contig, 93.6% of them closed, and the collection spans 212 sequence types and 96 capsule loci across three species (four taxa) of the complex. By providing ONT reads, parallel assemblies and per-isolate metadata for a well-characterised clinical collection, this resource supports high-resolution studies of KpSC diversity, including its mobile genetic elements.

## Background & Summary

*Klebsiella pneumoniae* is an opportunistic Gram-negative bacterium that colonises the human gut and is one of the most important causes of clinical infections, including those of the urinary tract, respiratory tract and bloodstream^1–4^. Carbapenem-resistant or extended-spectrum β-lactamase (ESBL) producing *K. pneumoniae* are classified as a critical-priority pathogen on the WHO bacterial priority pathogens list, and are amongst the leading contributors to antimicrobial resistance-associated deaths worldwide^5,6^. The clinical threat comes from two partly overlapping sources: (i) multidrug-resistant, healthcare-associated lineages carrying ESBLs or carbapenemases, and (ii) hypervirulent lineages, which typically carry multiple acquired hypervirulence loci and cause severe community-acquired infections in otherwise healthy individuals; a growing number of strains combine both resistance and hypervirulence^4,7^.

Close relatives of *K. pneumoniae*, including *K. variicola*, *K. quasipneumoniae* and others^4,7,8^, are formally recognised species that together form the *K. pneumoniae* species complex (KpSC), a grouping without formal taxonomic status. Members of the complex are notoriously difficult to distinguish by conventional microbiological methods yet differ in their epidemiology and clinical associations^4,9^. Whole-genome sequencing has therefore become central to the study and surveillance of the complex, enabling accurate species assignment, multi-locus sequence typing, capsule (K) and O-antigen locus typing, prophage and plasmid content, and detection of resistance and virulence determinants, all from a single assembly^10^. The isolates described in this dataset span four taxa of the KpSC and a broad range of sequence types and capsule loci (K-loci), reflecting this diversity.

KpSC genomes are notably rich in mobile genetic elements (MGEs), which are a key driver of horizontal gene transfer and play an important role in bacterial genome evolution^7,11–13^. These MGEs include plasmids, integrative elements, insertion sequences, transposons and prophages, and can carry antimicrobial resistance determinants, virulence determinants, bacterial defence systems and multiple genes aiding bacterial adaptation^12,14–16^. Because MGEs are frequently embedded in repetitive regions or occur in multiple copies, short-read sequencing alone often fails to resolve their structure and chromosomal context, leaving assemblies fragmented^15,17^. Long reads can span most of these repeats, and recent Oxford Nanopore Technologies (ONT) chemistries (R10.4 and R10.4.1) – particularly when combined with short-read polishing – now yield near-complete, high-accuracy bacterial genomes at a scale suitable for large isolate collections^18,19^. Paired long- and short-read data, together with the resulting hybrid assemblies, therefore provide a more complete substrate for studying resistance, virulence and gene flow in the complex than either platform alone ^15,20,21^.

Public repositories now hold a large number of KpSC genomes, but these are overwhelmingly short-read assemblies. For example, the NCBI Pathogen Detection *K. pneumoniae* group alone tracks more than 178,000 isolates (accessed October 2026)^22^, and multi-source collections such as the SpARK study of northern Italy (3,482 *Klebsiella* genomes from human, animal and environmental sources) were likewise sequenced on short-read platforms^23^. Many public genomes were also sequenced for a specific purpose, and most sequencing studies have focused on multidrug-resistant or hypervirulent infections^3^; the European survey of carbapenemase-producing Enterobacteriaceae (>1,700 genomes from 244 hospitals) is a prominent example^24^. Isolates from such sources are typically processed under heterogeneous protocols and are suboptimal for studying the diversity and evolution of MGEs. Collections of complete genomes are rarer, and one of the few coherent examples is the 568 complete KpSC genomes recently reported from Norway and the complementary study describing their plasmidome^25,26^. Complete long-read genomes therefore remain comparatively scarce for individual, well-characterised clinical collections, particularly those sampled without selection for resistance, lineage or outbreak status.

KASPAH (the ***K****lebsiella* **A**cquisition **S**urveillance **P**roject at **A**lfred **H**ealth) is an established collection of around 400 KpSC isolates, comprising all clinical isolates identified during routine diagnostics from patients admitted to hospitals in the Alfred Health network in Melbourne, Australia over a one-year period^3^, as well as isolates associated with asymptomatic carriage from individuals in intensive care^27^ and specialised geriatric care wards^28^. Isolates were collected irrespective of resistance, lineage or outbreak status, so the collection samples the KpSC circulating in a defined clinical setting and time window, encompassing both infection and carriage, with extensive accompanying epidemiological characterisation. To date, these isolates have been characterised mainly by Illumina short-read sequencing, with long-read sequencing carried out for only 99 representative genomes^29–31^.

Here we extend the collection with long-read sequencing and hybrid genome assemblies. Of the 391 KASPAH isolates we received, we sequenced 298 on ONT R10.4.1 flow cells: all 292 isolates without previous long-read data, and 6 of the 99 with existing long-read data, as controls. We compared the newly generated Nanopore data with previously available Illumina data and resequenced 21 isolates to resolve discrepancies between the datasets or to improve assembly quality. For 20 of these isolates, we also generated new Illumina reads. Two isolates (INF262 and KSB2_5D) could not be resolved. We release 296 isolates (290 new and the 6 controls), spanning four KpSC taxa, each with Nanopore-only, Illumina-only, and polished hybrid assemblies. The hybrids are highly contiguous, with a single chromosomal contig per isolate and 93.6% of chromosomes closed. For 11 isolates, the new Nanopore and Illumina data agree with each other but not with the Illumina data previously generated under the same isolate identifier; these are flagged in the accompanying tables.

Complete genomes of a collection sampled irrespective of resistance, lineage or outbreak status allow MGEs to be linked to lineage, niche and transmission, which short reads alone could not resolve. The data can also be reused as reference genomes for KpSC research and as a paired long- and short-read benchmark for assembly and polishing methods. All data, scripts and pipeline configurations are openly available (see Data Records and Code Availability).

## Methods

Throughout this descriptor, isolate denotes an entry of the KASPAH collection, identified by its laboratory identifier (e.g. INF255), and library denotes one Nanopore read set of that sample paired with one Illumina read set (e.g. INF255.1, see Sequencing). The suffixes .1 and .2 distinguish two colony morphologies picked from the same isolate and sequenced separately. We sequenced 298 isolates: 292 without previous long-read data and 6 with previous long-read data, included as controls. The first round generated 314 libraries. In a second round, 21 isolates were resequenced, generating 23 new libraries that replaced their 21 first-round libraries. The release therefore contains 316 libraries from 298 isolates (280 isolates with one library, 18 with a .1/.2 pair). All read processing, assembly, verification and remediation described below operate on libraries. Two isolates could not be resolved, and one library was kept for each of the other 296, so counts of 316 refer to libraries (see libraries.tsv) and counts of 296 to released genomes (see genomes.tsv).

### Isolate collection and DNA isolation

#### Isolate provenance

Bacterial isolates described in this study are derived from the KASPAH collection of clinical *Klebsiella* strains originating from a hospital network in Melbourne, Australia, as previously described^3,27,28^. Per-isolate metadata is available in those studies and summarized in libraries.tsv^32^. The collection (391 isolates) was shipped from Monash University, Melbourne, in November 2021 and arrived in Poland in December 2021 as glycerol stocks (1.0 ml LB/glycerol per tube); the stocks were kept frozen and transported on dry ice for culture recovery. Of these, 298 isolates, of which 292 had previously been sequenced only with Illumina short-read technology (available under BioProjects PRJEB6891 and PRJNA351909), were selected for long-read sequencing.

### Bacterial cultures

Frozen stocks were streaked by the quadrant method on Tryptic Soy Agar (TSA; Oxoid) and MacConkey agar (Oxoid) and incubated for 18 h at 37 °C to check purity. Five to ten randomly selected colonies were then transferred into a Microbank cryovial (Pro-Lab Diagnostics, Wirral, UK) and stored at −80 °C. Where colony morphology was heterogeneous (21 isolates), two morphologically distinct colonies (differing in colour and size) were picked and banked as separate stocks, named with the suffixes .1 and .2. Sixteen of these isolates were sequenced in the first round, and the other five already had long-read data. Two further isolates (INF255 and INF257) showed two colony morphologies on re-culture in the second round (see Sequencing). For DNA extraction, a single bead from a stock culture stored in a Microbank vial was used to inoculate 2 ml of LB broth (VWR International, Radnor, PA, USA) and incubated overnight at 37 °C with shaking. 0.4 ml of the culture was then transferred to a microfuge tube, and bacteria were pelleted by centrifugation at 5,000 × g for 5 min. The supernatant was removed with a pipette, and the bacterial pellet was subjected to gDNA extraction. For the 21 isolates resequenced in the second round (see Sequencing), cultures were re-established from the original shipped glycerol stocks and processed in the same way.

### DNA isolation

Genomic DNA was isolated via a magnetic bead-based method using the Agencourt GenFind v2 kit (Beckman Coulter, Brea, CA, USA) according to the manufacturer’s instructions. In brief, the bacteria were lysed using a mixture of GenFind lysis buffer, GenFind Proteinase K and PureLink RNase A (Thermo Fisher Scientific, Waltham, MA, USA) at 37 °C for 30 min. Next, GenFind binding buffer containing magnetic beads was added to capture the released DNA. The beads with attached DNA were washed with GenFind wash buffers and the DNA was eluted in 70 µl of 10 mM Tris pH 8.0. Purity of the obtained DNA was assessed with a NanoDrop spectrophotometer (Thermo Fisher Scientific, Waltham, MA, USA), and the DNA concentration was measured with the dsDNA High Sensitivity Assay on a Qubit fluorometer (Thermo Fisher Scientific, Waltham, MA, USA).

### Sequencing

#### Library preparation and long-read sequencing

Whole-genome sequencing libraries were prepared from 400 ng of gDNA using an Oxford Nanopore native barcoding kit (Native Barcoding Kit 24 V14, Oxford Nanopore Technologies, Oxford, UK) following the manufacturer’s protocol. One pilot run (KLE02, 11 libraries) used the earlier R10.4 chemistry (Native Barcoding Kit 12, SQK-NBD112-96, on an R10.4 flow cell, FLO-MIN112); all other runs used R10.4.1 flow cells. Briefly, the DNA was end-prepared and repaired, then native barcodes were ligated. Barcoded samples were pooled per run (twelve samples per pool), and 20 fmol of each pooled library was loaded onto a nanopore flow cell. Sequencing was performed at the Jagiellonian University Genomics Core Facility (JU GCF) across 31 multiplexed runs on MinION and GridION devices (Oxford Nanopore Technologies). Each run lasted 72 h, with MinKNOW used for data acquisition. The device, flow cell type, barcoding kit, sampling rate, basecalling model and basecalling batch size for each run are listed in Supplementary Table S1.

Following the sequencing, raw FAST5 signal files were converted to POD5 (*pod5* v0.3.35^33^), validated and merged per run, then basecalled with Dorado v0.9.6^34^ (CUDA 12.8.0) in super-accurate (SUP) mode on GPU nodes with Nvidia GH200 chips; v0.9.6 was retained as the most recent Dorado release still supporting 4 kHz data. The R10.4.1 SUP model was matched to each run’s sampling rate (v4.0.0 at 4 kHz, v4.3.0 at 5 kHz). Reads were demultiplexed with *dorado demux* (--no-classify --emit-fastq) using the barcodes assigned at basecalling. Barcode cross-talk between multiplexed libraries was excluded by manual inspection of the demultiplexed read sets.

#### Illumina short-read sequencing and data

Of the 316 libraries, 22 (from 20 isolates) were paired with new Illumina reads generated from the same DNA extracts used for Nanopore sequencing (see Resequencing and library matching). For these, sequencing libraries were prepared with the Nextera XT DNA Library Preparation Kit (Illumina) and sequenced on an Illumina NextSeq 2000 instrument (2 × 151 bp) at JU GCF.

For all other 294 libraries, archived paired-end Illumina reads from the earlier short-read characterization of the collection^3,27,28^ were retrieved from SRA. Library preparation, sequencing platform and read-length details for those reads are described in their original studies.

#### Resequencing and library matching

Sequencing of the collection was carried out in two rounds. The first produced 314 Nanopore libraries: 282 from isolates with a single colony pick, and 32 from 16 isolates that had two colony morphologies. Following cross-platform comparison and assembly quality assessment of the first-round libraries (see Selection of isolates for resequencing), 21 isolates were re-cultured from the original glycerol stocks and resequenced: 20 on both Nanopore and Illumina platforms, and one (KSB1_1E) on Nanopore only due to low long-read depth (figure 1). Two of the 21 isolates showed two colony morphologies on re-culture. The 23 second-round libraries replaced the 21 first-round libraries of those isolates, so the final set of 316 libraries comprises 293 first-round and 23 second-round libraries.

**Fig. 1.**
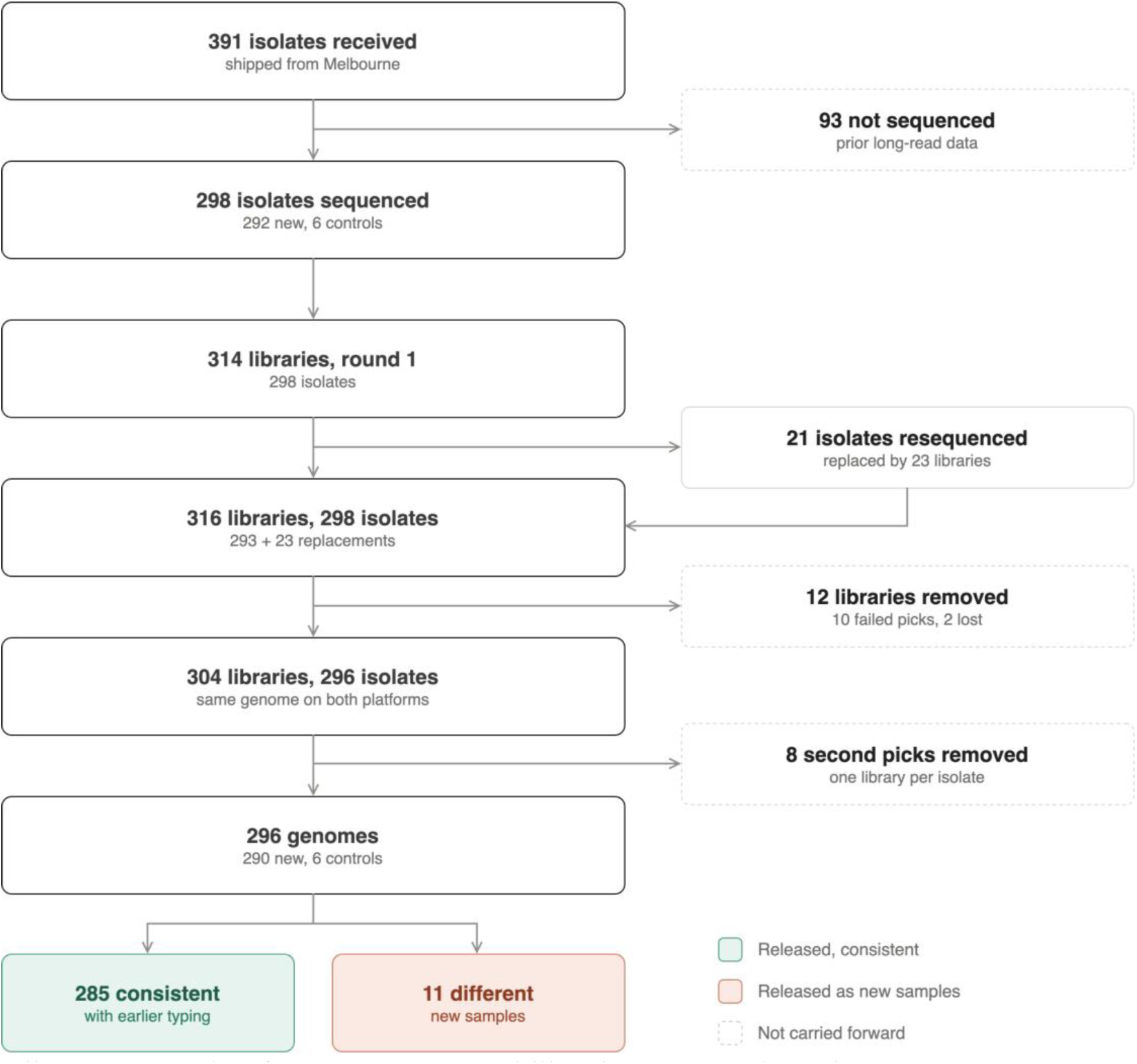
Library accounting from 316 sequenced libraries to 296 released genomes.

Each of the 316 libraries comprises one Nanopore read set and one Illumina read set. For the 22 second-round libraries sequenced on both platforms, the Illumina read set is the newly generated one; the archived reads deposited under the same isolate identifier were not used for these libraries. The other 294 libraries are paired with archived reads, deposited under 278 run accessions; 16 of these accessions are shared by the two colony picks of an isolate, so the two libraries of such a pair have distinct Nanopore read sets but the same Illumina read set. The Nanopore run and barcode, and the Illumina source and accession of each library are listed in libraries.tsv^32^.

### Read processing

Demultiplexed long reads were quality-filtered with Filtlong v0.3.1^35^ (--min_length 1000 --keep_percent 90), and paired-end Illumina reads were processed with fastp v0.23.4^36^ with default settings. The resulting quality-filtered reads provided the input for all subsequent assemblies.

To screen for contamination and mixed cultures, we classified the raw (pre-filtering) Nanopore reads from each library with Kraken2 v2.17.1^37^ against the standard database (k2_standard_20251015). Libraries were flagged as contaminated (a non-*Klebsiella* genus ≥ 5% of reads), mixed (≥ 2 *Klebsiella* species each ≥ 20% of reads) or as having a low *Klebsiella* fraction (< 50% of reads assigned to *Klebsiella*). Where verification confirmed contamination or a mixed culture (six libraries; see Remediation of flagged libraries), the long reads were taxonomically filtered before re-assembly using the per-read Kraken2 classifications and the extract_kraken_reads.py script from KrakenTools^38^, and the selected reads were then quality-filtered with Filtlong as described above.

For libraries whose yield in the first sequencing round was insufficient, we sequenced them again in later runs of the same round and merged the read sets after basecalling and demultiplexing, before quality filtering, using the RUN:BARCODE tokens recorded in libraries.tsv^39^.

### Single-platform assembly and typing

We generated Nanopore-only and Illumina-only assemblies for library verification, followed by ONT–Illumina hybrid assemblies for the selected libraries (see Verification and selection of genomes and Hybrid assembly). Nanopore-only assemblies were produced from the quality-filtered reads with Flye v2.9.6^40^ (--nano-hq --iterations 1). Illumina-only assemblies were produced with Unicycler v0.5.0^41^ (SPAdes v4.2.0^42^, racon v1.4.20^43^) under default settings. Per-assembly statistics were computed using seqkit v2.11.0^44^, and per-contig length, circularity and mean coverage were extracted from Flye output. Contigs of at least 4 Mb were classified as chromosomal. Full tool versions for every stage are given in Supplementary Table S2.

We assessed the agreement between sequencing platforms using two complementary approaches, which informed the subsequent verification steps. First, the quality-filtered Illumina read pairs were aligned to the Nanopore-only assembly with minimap2 v2.30^45^ (-ax sr), and the mapping rate was quantified with samtools v1.15.1 flagstat^46^. Second, both assemblies were typed independently with Kleborate v3.2.4^10^ (preset kpsc), and their species, sequence type (ST) and K-locus calls were compared, with STs matched after normalising novel-allele (-nLV) suffixes; libraries with matching calls for all three were considered typing-concordant. The same Kleborate settings were later used to type the hybrid assemblies (see Data Overview). Single nucleotide polymorphisms (SNPs) were called by mapping Illumina reads to the corresponding Nanopore-only assembly after Medaka polishing, using minimap2 v2.30^45^ (-ax sr) and bcftools v1.23^47^ (mpileup with minimum mapping and base quality 20; call -m --ploidy 1), retaining SNPs with QUAL ≥ 30, depth ≥ 10 and an alternative-allele fraction ≥ 0.9.

### Verification and selection of genomes

Before hybrid assembly, we selected genomes for release in four steps: (i) we assessed each library against the read- and assembly-level criteria described above, (ii) remediated flagged libraries, (iii) verified the identity of the remaining genomes and (iv) selected one genome per isolate.

#### Selection of isolates for resequencing

The 314 first-round libraries were processed and compared between platforms using the same procedures subsequently applied to the final dataset (see Read Processing and Single-platform assembly and typing). This identified 21 isolates that required resequencing: 13 whose Nanopore-only and Illumina-only assemblies disagreed on typing, with Illumina read mapping rates of 75.9 to 88.2%; five whose long-read assemblies remained fragmented; two whose long reads indicated a mixed *Klebsiella* culture; and one (KSB1_1E) with an estimated long-read depth of ∼9x, substantially below the median of 151x in the final dataset. These isolates were re-cultured and resequenced in the second round (see Sequencing), with both read sets of each new library generated from the same DNA extract; for KSB1_1E only the Nanopore library was repeated, as its archived short reads were unaffected. The second round generated 23 libraries that replaced 21 first-round libraries, increasing the total from 314 to 316. All subsequent analyses concern the final set of 316 libraries; the replaced first-round libraries are not considered further.

#### Verification of sequenced libraries

A library passed verification automatically if it met four criteria, based on the read- and assembly-level analyses described above: (1) exactly one chromosomal contig in the Nanopore-only assembly; (2) at least 95% of Illumina reads mapping to the Nanopore-only assembly; (3) matching species, ST and K-locus calls between the Nanopore-only and Illumina-only assemblies; and (4) no contamination flag from Kraken2. These criteria were applied to the final set of 316 libraries, after the platform mismatches found in the first round had been resolved by resequencing (see Selection of isolates for resequencing); for the 22 second-round libraries, the newly generated Illumina reads were used. Of the 316 libraries, 288 met all four criteria and passed verification without further inspection. The remaining 28 libraries did not meet at least one of these criteria and were flagged for further inspection (contamination, n=16; mapping rate, n=12; K locus, n=12; ST, n=10; chromosome count, n=8; species, n=7). We inspected each library and assigned it to one of seven categories: nine passed on inspection (i–iii), nine were routed to remediation (iv–vi), and ten were low-quality duplicate picks (vii).

i. Borderline mapping rate (n=3). Libraries KSB1_5C (94.98%), INF050 (94.90%) and INF340 (93.58%) fell short of the 95% mapping threshold. Most of the unmapped Illumina reads came from small (1.5–4 kb), high-copy plasmids absent from the Nanopore-only assemblies, rather than a second organism or strain. As these libraries met all other criteria, we passed them.
ii. *Escherichia* signal from a plasmid (n=2). Kraken2 assigned approximately 5% of reads in each library to *Escherichia*. We extracted and inspected these reads: they mapped exclusively to a plasmid typically found in *E. coli*, so we treated the flag as a false positive for contamination.
iii. Unsupported mixture flag (n=4). Kraken2 flagged a possible mixture of two *Klebsiella* species, but no other evidence supported it: each library assembled to a single chromosome of the expected size, and both platforms produced the same species, ST and K locus. We passed them, and noted that all four also matched the historical typing on species, K locus and MLST profile (see Verification of isolate identity).
iv. Mixture of two *Klebsiella* species (n=4). Additional evidence supported the Kraken2 classification: each library assembled to roughly twice the expected genome size (10.4– 12.4 Mb); three also showed inconsistent typing between platforms. We routed all four libraries to decontamination. We ruled out barcode cross-talk as the cause: in each library the second strain accounted for a large percentage of reads, not the small fraction expected from barcode bleed-through.
v. *Escherichia* contamination (n=2). Kraken2 assigned a substantial proportion (22.4% for KSB1_2I and 58.9% for KSB2_4A) of reads to *Escherichia* in both libraries. Both libraries assembled to roughly twice the expected genome size. We routed them to decontamination.
vi. Unresolved assembly (n=3). Standard Flye assemblies contained 4–30 contigs without a closed chromosome across the read depth tested. We routed these libraries to consensus re-assembly with Autocycler.
vii. Low quality duplicate picks (n=10). Each belonged to a .1/.2 pair in which the other colony pick passed verification. We discarded them without remediation because a verified library was already available for the same isolate.

In total, 297 of the 316 libraries passed verification (288 automatically and 9 on inspection), 9 were routed to remediation (6 to decontamination and 3 to consensus re-assembly), and 10 were discarded as low-quality duplicate colony picks. The criteria each library failed, its category and its outcome are given in libraries.tsv^39^.

#### Remediation of flagged libraries

Flagged libraries were remediated before hybrid assembly, and a successful remediation produced either a filtered long-read set or a reassembled long-read genome for use in the hybrid assembly pipeline (see Hybrid assembly).

For the six libraries routed to decontamination (INF186, INF216, INF262, KSB2_5D, KSB1_2I and KSB2_4A), we selected reads using their per-read Kraken2 classifications (see Read processing). For four libraries containing a mix of two *Klebsiella* species (INF186, INF216, INF262, KSB2_5D), we retained reads assigned to the species recorded in the historical typing of the isolate (*K. quasipneumoniae* taxid 1463165, *K. variicola* 244366 or *K. pneumoniae* 573, including child taxa). For two libraries carrying *Escherichia* (KSB1_2I, KSB2_4A), we instead removed reads assigned to the contaminant. In all six cases, we performed taxonomic selection on the raw, unfiltered long reads. We then quality-filtered and reassembled the selected reads and typed the resulting assemblies with Kleborate as described above. Four libraries were recovered: INF186, INF216, KSB1_2I and KSB2_4A; they assembled to 5.11–5.51 Mb in 1–6 contigs and were typing-concordant with their Illumina-only assemblies. Two other libraries (INF262, KSB2_5D) could not be recovered. Both came from the second sequencing round, so these isolates had already been re-cultured from the original stocks and resequenced on both platforms from a single DNA extract. For INF262, the expected *K. pneumoniae* ST221/KL39 accounted for only 14% of reads, and assembled into 117 contigs, which differed from the historical MLST profile (ST221) at six of seven loci on clean, unstarred allele calls; neither of the other organisms (*K. variicola* and *K. michiganensis*) matched the historical typing, so no organism in the library could be identified as the isolate. For KSB2_5D, decontamination retained the *K. variicola* reads and produced an assembly matching the historical typing on species, K locus and all seven MLST loci, but the Illumina reads from the same library proved to be *K. pneumoniae* (ST35, differing at all seven MLST loci and sharing only the KL53 capsule call); as the two read sets describe different organisms, no hybrid assembly could be built, and the isolate was discarded.

For the three libraries routed to reassembly (INF205, INF096, INF294), we used Autocycler v0.5.2^48^, with read depth optimised separately for each library. Reads were subsampled into four subsets, each assembled independently with Flye v2.9.6, Raven v1.8.3, miniasm v0.3-r179 with minipolish v0.2.0, and NECAT v0.0.1_update20200803. We then reconciled the resulting assemblies using the standard Autocycler pipeline. From each consensus assembly we retained the chromosome and any circular contig of at least 10 kb; shorter and linear contigs were discarded because they could not be reliably distinguished from assembly artefacts. This filter applied only to these three libraries.

Re-assembly resolved all three libraries. For INF205, the chromosome, previously fragmented into 3.15 and 2.19 Mb contigs at all tested read depths, was recovered as a single 5.2 Mb contig, together with a 111 kb circular plasmid. INF096 (previously 30 contigs, 5.96 Mb) yielded a 5.33 Mb linear chromosome, and a 142 kb circular plasmid. INF294 (previously 23 contigs, 6.00 Mb) yielded a 5.23 Mb circular chromosome and two plasmids of 278 and 183 kb.

Overall, seven of the nine remediated libraries were recovered (four by decontamination and three by consensus re-assembly) while two (INF262 and KSB2_5D) were excluded. Together with the 288 libraries that passed verification automatically and the nine that passed after inspection, this left 304 libraries for identity verification (representing 296 genomes).

#### Verification of isolate identity

We applied the verification checks twice. In the first round (314 libraries), we compared each Nanopore assembly with the archived Illumina data generated for the same isolate identifier in earlier studies^3,27,28^. We resequenced 21 isolates: 13 because the typing of the two assemblies disagreed and only 75.9–88.2% of the archived Illumina reads mapped to the Nanopore assembly, and eight because of fragmented assemblies (5), mixed cultures (2) or low long-read depth (1) (see Selection of isolates for resequencing). For these isolates, we returned to the original stocks and repeated the sequencing, this time generating new Illumina reads from the same DNA extract (22 libraries from 20 isolates). The rest of this section concerns the final set of 316 libraries, of which 304 entered identity verification after the earlier checks and remediation.

We first assessed whether the Nanopore and Illumina data from each library represented the same genome. For all 304 libraries, we compared the independently generated Nanopore-only and Illumina-only assemblies using whole-genome average nucleotide identity (ANI), together with Illumina read mapping rates and agreement in species, sequence type (ST) and K-locus assignments. The ANI analysis included all 608 single-platform assemblies and was performed using sourmash v4.9.4^49^, with genome sketches generated with *sourmash sketch dna* (k = 31, scaled = 100) and compared all-against-all with *sourmash compare --ani --containment*. For all 304 libraries, ANI between the two assemblies from the same library was at least 0.99882, and this pairing ranked first for 285 libraries. For the remaining 19, the highest-scoring match was an assembly of the same ST, with an ANI difference of less than 6.5 × 10⁻⁵. Together with the mapping rates and agreement in species, ST and K locus, these results support the conclusion that the two read sets from each of the 304 libraries represented the same genome, within the resolution of these tests, which cannot distinguish near-identical isolates of the same lineage.

We then compared the 304 libraries with the historical typing reported for the same isolate identifiers in earlier studies^3,27,28^. We compared species, the MLST allele profile (allele by allele, because ST names differ between database versions) and the K locus. For 292 libraries, species and MLST agree with the historical typing. For four of these (INF033, INF267, INF311 and KSB1_3E), the K-locus name differs. The historical calls were made with Kaptive 2, and Kaptive 3 gives the same K locus on the archived Illumina reads as on the Nanopore assembly, so we regard these four as consistent with the historical data. For the remaining 12 libraries, three to seven of the seven MLST alleles differ from the historical typing, and in four of them the species differs as well. Eleven of these libraries are the only libraries of their isolates. For the twelfth, INF257.1, the second colony pick (INF257.2) agrees with the historical typing. All 12 were sequenced in the second round with new Illumina reads, and the new Nanopore and Illumina read sets agree with each other. We mapped both the new and the archived Illumina reads from these isolates to their Nanopore-only assemblies. The new reads mapped at 98.6–99.8% with 0–60 SNPs, whereas the archived reads mapped at 70.0–88.0% with 25,441–224,978 SNPs. These 11 newly sequenced genomes therefore represent strains genetically distinct from those described in earlier studies under the same isolate identifiers: INF034, INF167, INF187, INF202, INF226, INF227, INF229, INF251, INF255, INF332 and KSB1_10A. The data do not show when or how the difference arose. We release them as new samples under new BioSample records within the same BioProject and flag them in the accompanying tables. The 304 libraries represent 296 isolates, and the selection of one library per isolate is described next.

#### Library selection and accounting

Eighteen isolates were represented by two colony picks. For ten of them, only one pick passed verification (see Verification of sequenced libraries), and we excluded the other at that stage. The 304 libraries that entered identity verification therefore represent 296 isolates: 288 with one library and eight with two. For the eight isolates with two libraries, both picks passed all previous steps, and we kept one by ranking the two on agreement with the historical typing, mapping rate, properly-paired rate and contig count. Historical typing decided one pair (INF257, whose two picks are distinct strains and only one, INF257.2, agrees with the historical typing), mapping rate five, and properly-paired rate one (INF136). For INF315 the two picks were indistinguishable on every metric, and we kept the .1 pick. In total, 296 of the 316 libraries, one per isolate, were carried forward to hybrid assembly (Fig. 1). We excluded the remaining 20 libraries: 18 colony picks of isolates represented in the released set by their sibling library (ten at verification and eight at selection), and two libraries of isolates that could not be recovered (INF262 and KSB2_5D; see Remediation of flagged libraries).

The 296 genomes comprise 285 that are consistent with the historical typing and 11 that differ (listed in Verification of isolate identity); 290 are new isolates (i.e., without pre-existing long-reads) and six are controls (i.e., with pre-existing long-reads).

### Hybrid assembly

#### Pipeline

Hybrid assemblies were produced with clinopore-nf v0.2^50^ (Nextflow v23.04.1) from quality-filtered reads, or from decontaminated long reads for four libraries (see Remediation of flagged libraries). The pipeline chains Flye v2.9.5 assembly, Medaka v1.7.0^51^ long-read polishing (model r1041_e82_400bps_sup_g615, the closest available match to the SUP basecalling models), Polypolish v0.5.0^52^, and POLCA (MaSuRCA v3.4.2)^53^ short-read polishing, with bwa v0.7.17^54^ as the short-read aligner in both polishing steps. Read filtering and read QC within the pipeline were disabled, as the reads had already been quality-filtered during read processing, and the pipeline was run with 16 threads per process.

#### Libraries polished from an existing long-read assembly

For nine libraries, we bypassed the assembly stage of the hybrid pipeline and instead polished an existing, verified long-read assembly. For six of them, the clinopore-nf pipeline did not yield a usable genome: for two (INF074 and KSB2_3C), Flye stopped without assembling any sequence, although the standalone Flye run on the same reads had completed normally; we could not determine the cause. For four it returned a chromosome that was fragmented or altered relative to the assembly already obtained from the same reads using Flye, with chromosome-length differences of 95 kb to 2.06 Mb. Three additional libraries were recovered via consensus re-assembly (INF205, INF096 and INF294; see Remediation of flagged libraries). All nine existing assemblies had passed verification and contained exactly one chromosomal contig. We therefore applied the standard Medaka, Polypolish and POLCA polishing steps directly to these assemblies. All nine reproduced their source assembly’s contig count exactly, with final chromosome lengths within 205 bp of the source.

#### Assembly routes

The 296 released hybrid genomes therefore reach their final form by four routes: 283 were assembled and polished entirely within the hybrid pipeline from unmodified quality-filtered reads. Four were assembled and polished within the pipeline from taxonomically decontaminated long reads, six were polished from a standalone long-read assembly after the pipeline’s assembly step failed to reproduce it, and three were polished from a multi-assembler consensus assembly. All four routes apply the same Medaka, Polypolish and POLCA polishing chain, and the route is recorded per isolate in libraries.tsv^32^. Obtained hybrid assemblies were then typed with Kleborate as described above, and their completeness and contamination were assessed using CheckM2 v1.1.0^55^ (reference database v1.1.0; see Data Overview and Technical Validation).

### Ethics

Bacterial isolates sequenced and described in this study were collected during the *Klebsiella* Acquisition Surveillance Project at Alfred Health (KASPAH)^3,27,28^. Ethical approval for the collection of these isolates and the associated clinical data was granted by the Alfred Hospital Ethics Committee (Melbourne, Australia; project numbers 550/12 and 526/13), under which a consent waiver was granted for the inclusion of limited, de-identified patient data. The present study only includes bacterial whole-genome sequencing data; isolates are identified solely by their laboratory identifiers, and no patient-related or otherwise identifying host data were generated, accessed, used or included at any stage. No additional ethical approval was therefore required for this work.

## Data Overview

The collection spans four taxa of the species complex: *K. pneumoniae* (226 isolates, 76.4%), *K. variicola* subsp. *variicola* (56, 18.9%), *K. quasipneumoniae* subsp*. similipneumoniae* (11, 3.7%) and *K. quasipneumoniae* subsp*. quasipneumoniae* (3, 1.0%). The collection encompasses 212 distinct STs, of which 176 (83.0%) are represented by a single isolate. The most frequent, ST323, is represented by eight isolates. We also identified 96 distinct K-loci, with KL30 being the most common (15 isolates). Four genomes had K-locus calls below Kaptive’s confidence threshold; excluding these did not change the number of distinct K loci.

**Table 1.** Composition and assembly statistics per species. n_closed_chromosome is the number of assemblies whose chromosomal contig was reported as circular; n_fully_circular is the number in which every contig, chromosome and plasmid alike, was circular. Values in the "All" row for distinct STs and K loci are counts over the whole collection, not column sums, since sequence types and capsule loci are shared between species.

| species | N isolates | N distinct ST | N distinct K locus | N closed chr. | % closed chr | N fully circular |
|---|---|---|---|---|---|---|
| *Klebsiella pneumoniae* | 226 | 155 | 80 | 212 | 93.8 | 172 |
| *Klebsiella variicola* subsp. *variicola* | 56 | 46 | 31 | 53 | 94.6 | 42 |
| *Klebsiella quasipneumoniae* subsp. *similipneumoniae* | 11 | 8 | 8 | 9 | 81.8 | 7 |
| *Klebsiella quasipneumoniae* subsp. *quasipneumoniae* | 3 | 3 | 2 | 3 | 100.0 | 3 |
| All | 296 | 212 | 96 | 277 | 93.6 | 224 |

## Data Records

All data generated in this study are deposited at Figshare^32^ and the Sequence Read Archive (SRA) under BioProjects PRJEB6891 and PRJNA351909. The dataset comprises four categories of records: (1) sequencing data generated in this study, comprising Oxford Nanopore long reads for all 316 libraries and Illumina short reads for the 22 libraries resequenced here (deposited at SRA for the 296 released libraries, and at Figshare for the 20 excluded libraries), (2) genome assemblies in three configurations per isolate, (3) per-library and per-genome metadata tables, and (4) pipeline configurations and code (see Code Availability). The Illumina short-read data for the remaining libraries were published previously and are available under their original accessions^3,27,28,39^. Per-isolate accession numbers for all records are listed in the libraries.tsv^39^. New data are linked to the existing BioSample of each isolate, except for the 11 flagged genomes, which are deposited under new BioSample records.

### Sequence read data

Sequencing data generated in this study are deposited for all 316 libraries. Reads from the 296 libraries used to generate the released genomes are deposited in the SRA. Reads from the 20 excluded libraries are provided in the Figshare^32^ record instead because many do not match the isolate identifier assigned to them and therefore cannot be linked to the corresponding BioSample. These reads are provided to allow the quality-control outcomes reported here to be reproducible. The 21 first-round libraries replaced by resequencing are not deposited; the reasons for resequencing are described in Methods (Selection of isolates for resequencing).

i. **Nanopore long reads**. Per-library merged, demultiplexed reads in gzip-compressed FASTQ format are deposited at SRA under BioProjects PRJEB6891 and PRJNA351909 for the 296 released libraries, and in the Figshare record for the 20 excluded libraries.
ii. **Illumina short reads generated in this study.** Paired-end reads from the 22 resequenced libraries are provided as gzip-compressed FASTQ files (<library>_R1.fastq.gz, <library>_R2.fastq.gz). Reads for the 18 libraries in the released set are deposited at SRA under the same BioProject, and those for the four excluded libraries are in the Figshare record.
iii. **Illumina short reads reused from earlier work.** Short reads for the remaining 294 libraries were generated previously and are not re-deposited here; their original SRA run accessions are recorded per library in libraries.tsv.

### Genome assemblies

Three assemblies are provided for each released isolate, all in FASTA format: a Nanopore-only assembly, an Illumina-only assembly, and an ONT–Illumina hybrid assembly (the primary record). For the three libraries re-assembled using the consensus approach, the Nanopore-only assembly is the consensus assembly. Assembly graphs are additionally provided in GFA format for all hybrid assemblies. Assemblies are deposited at Figshare^32^. Files follow the naming convention <isolate_id>_<assembly_type>.fasta (e.g. INF001_hybrid.fasta).

Hybrid and Illumina-only assemblies for the 99 KASPAH isolates with previous long-read data, generated previously under a different protocol, are provided as a separate archive in the same Figshare record (KASPAH99_assemblies.zip). Of those, 93 genomes were not sequenced, processed or quality-controlled in this study and are not included in any statistics reported here; they are only provided for completeness of the collection. However, six of the 99 isolates (INF007, INF008, INF014, INF072, INF336 and KSB2_9B) were resequenced here as controls, and their new genomes are part of the main release and its statistics.

### Metadata and quality-control tables

Two tables accompany the dataset, and are deposited in the Figshare record:

1. libraries.tsv – library and isolate identifiers, cohort and source, Nanopore run and barcode, Illumina source and accession, verification and QC outcomes, historical typing of each isolate (species, MLST alleles, K locus and its confidence), whether the new typing is consistent with it, and assembly route

2. genomes.tsv – Nanopore and Illumina read statistics, assembly statistics (contig count, total assembly and chromosome length, circularity), CheckM2 completeness and contamination, Kleborate species, ST, K- and O-locus calls for the hybrid assemblies

Statistics in genomes.tsv are reported for the 296 released genomes; libraries.tsv covers all 316 sequenced libraries, including those excluded from the released set.

Two further tables are provided as Supplementary Tables with this article:

1. Supplementary Table S1. ONT run metadata, one row per sequencing run
2. Supplementary Table S2. Software versions used to generate and process the dataset.

### Technical Validation

The technical quality of the resource was evaluated at three levels: the sequencing reads, the resulting assemblies, and the agreement between the two independent sequencing platforms, which we assessed by read mapping, genome-level ANI and independent genotyping. Read, assembly and typing statistics below describe the 296 genomes in the released set. Contamination screening, read mapping and cross-platform typing concordance are reported over all 316 sequenced libraries, since those analyses are what determined which libraries were released.

### Read validation

The Nanopore read libraries provided deep long-read coverage across the collection. After quality filtering, the libraries from which the released assemblies were built yielded a total of 271.5 Gbp, with a per-isolate mean of 76,710 reads (median 66,580; range 4,734–567,129) and 917 Mbp of sequence (median 842 Mbp). Long-read depth over the final assembly length averaged 166× (median 152×; range 14–661×). Read length and base quality were consistent with R10.4.1 super-accurate basecalling, with a mean read N50 of 18,224 bp (median 18,325 bp), a mean per-read quality of Q16.8 (median Q16.95), and 85.9% of bases at Q20 or above. The matched Illumina libraries yielded a mean of 2.74 million read pairs per isolate (median 2.58 million; range 1.17– 7.80 million), totalling 207.6 Gbp, with 93.1% of bases at Q30 or above and a mean short-read depth of 127× (median 118×). Per-isolate read statistics are provided in genomes.tsv^32^.

Sequencing yield and base quality alone do not establish that a library derives from a single organism. Therefore, every library was additionally screened for contamination and mixed cultures by taxonomic classification of its raw Nanopore reads against the Kraken2 standard database. 300 of the 316 libraries (94.9%) passed without any flag. Libraries were flagged as carrying non-*Klebsiella* reads, as mixed *Klebsiella* cultures where two species each accounted for at least 20% of classified reads, or as having a *Klebsiella* read fraction below 50%. Flagged libraries were handled through the remediation procedures described in the Methods, and those that could not be confidently resolved were withheld from the final assembly set. The distribution of *Klebsiella*-genus read fractions, together with the flagging thresholds, is shown in Fig. 2.

**Fig. 2.**
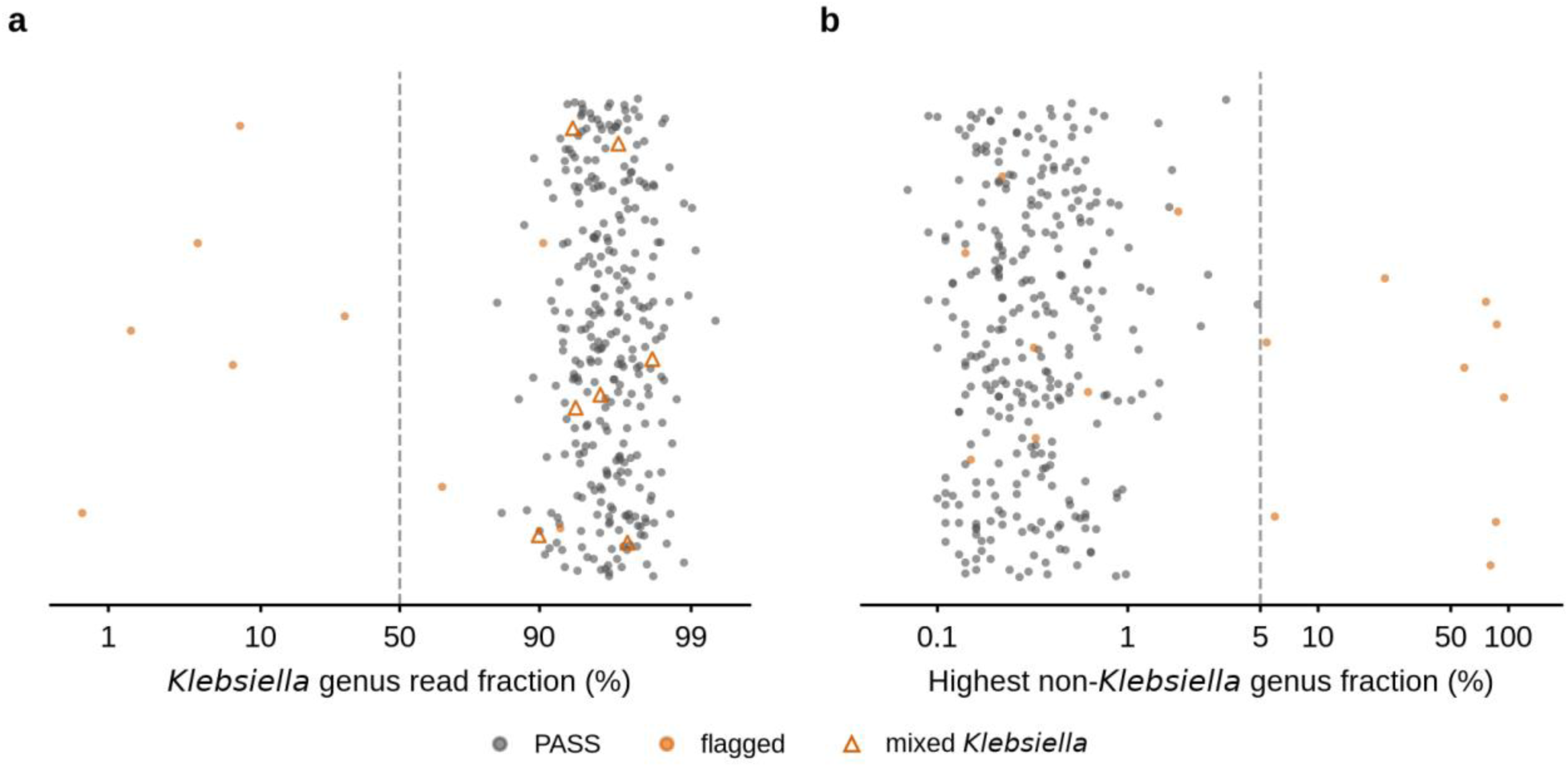
Distribution of *Klebsiella*-genus read fractions from Kraken2 classification of raw Nanopore reads, across the 316 screened libraries, with the flagging thresholds marked. **(a)** Fraction of reads assigned to the genus *Klebsiella*, on a logit scale. The dashed line marks the 50% low-*Klebsiella* threshold. Open triangles mark libraries flagged as mixed *Klebsiella* cultures, in which two *Klebsiella* species each accounted for at least 20% of reads (n = 7). **(b)** Fraction of reads assigned to the most abundant non-*Klebsiella* genus, on a log scale. The dashed line marks the 5% contamination threshold.

### Assembly validation

The hybrid assembly strategy yielded highly contiguous genomes with closed chromosomes in most cases. Assemblies contained a mean of 2.8 contigs (median 2; range 1–16). Every assembly resolved into exactly one chromosomal contig of 5.03–5.66 Mbp (mean 5.32 Mbp, mean GC 57.47%), and 277 of the 296 chromosomes (93.6%) were circular; the median assembly N50 was 5.31 Mbp and chromosomal contigs were recovered at a median coverage of 152×. The remaining contigs are extrachromosomal: 236 isolates (79.7%) carried at least one (mean 1.8 per isolate across the collection; maximum 15), and in 224 assemblies (75.7%) every contig, chromosome and plasmid alike, was circular. Single-contig status is not used here as a completeness measure: the absence of extrachromosomal contigs may reflect either their true absence from the isolate or a failure to capture or assemble them. Chromosome circularization is therefore the completeness measure reported. Per-assembly statistics for the final hybrid set are given in genomes.tsv^32^.

Nine of the released genomes were polished from a long-read assembly generated outside the hybrid pipeline (see Methods). For each of these, polishing reproduced the source assembly’s contig count exactly and its chromosome length to within 205 bp, so these genomes carry the structure of the verified long-read assembly from which they were built, with short-read polishing applied by the same chain used for the rest of the collection. Across all released genomes, polishing changed chromosome length by a median of 18bp relative to the Nanopore-only assembly.

To document the contribution of each sequencing platform, we compared the three assembly types. Illumina-only assemblies were substantially more fragmented, with a mean of 112.8 contigs per genome (median 96; maximum 390), against a mean of 2.8 contigs for both the Nanopore-only and hybrid assemblies (median 2; maximum 13 and 16 respectively). Illumina-only assemblies also recovered slightly less sequence. Per isolate, the hybrid assembly was on average 81.4 kb longer than the Illumina-only assembly of the same isolate (SD 67.5 kb; range −123.0 to +550.0 kb), around 1.5% of a typical genome. Hybrid and Nanopore-only assemblies are near-identical in length because the hybrid is a polished long-read assembly of the same reads. The hybrid assemblies are provided as the primary genome resource because they combine the structural completeness of the long-read assemblies (a single closed chromosome in 277 of 296 genomes) with short-read base-level correction. Contig-count and assembly-length distributions for the three strategies are shown in Fig. 3.

**Fig. 3.**
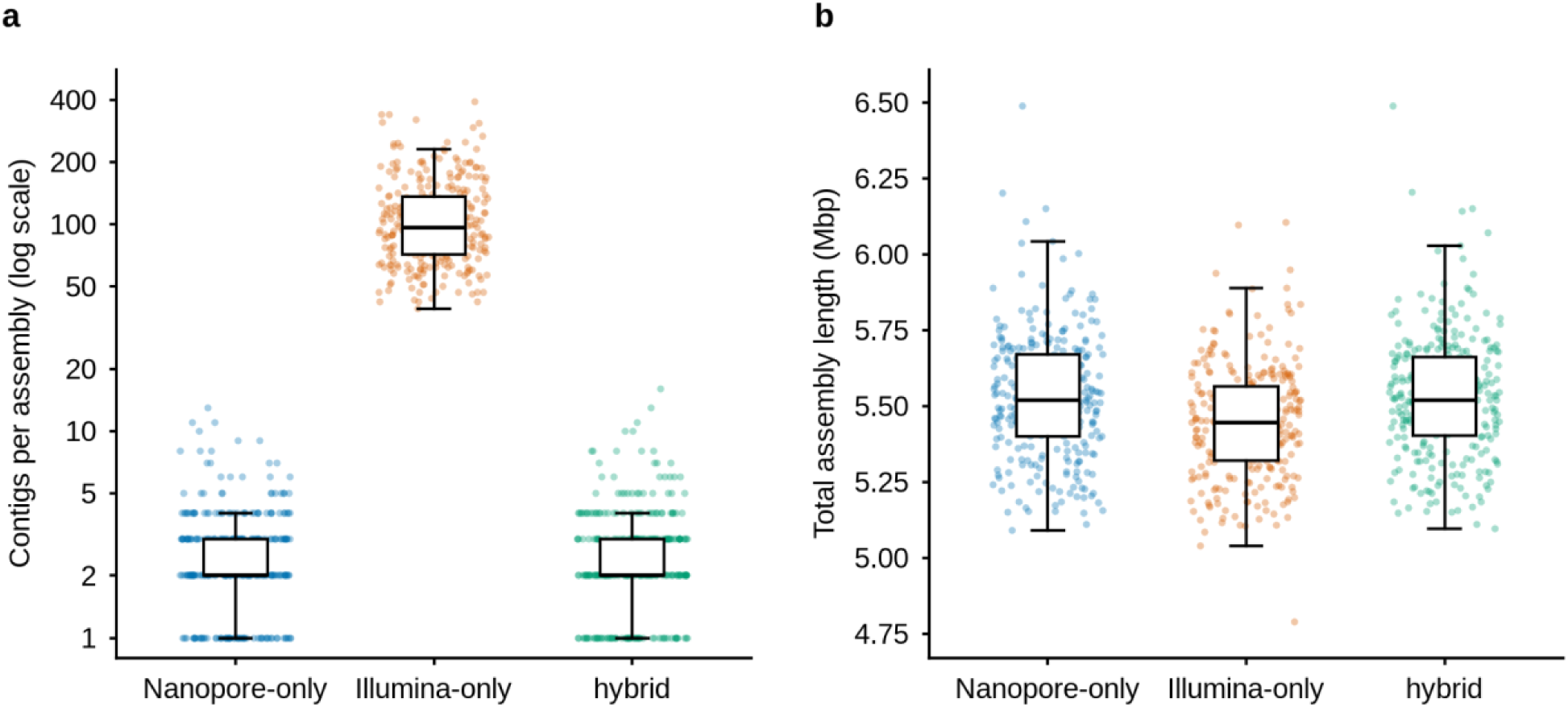
Contig count (a) and total assembly length (b) for the three assembly strategies across the 296 released isolates: Nanopore-only (blue), Illumina-only (orange) and hybrid (green).

While assembly contiguity reflects the degree of fragmentation of a genome assembly, it does not assess the completeness or contamination of its genomic content. Therefore, as a complementary metric, we assessed assembly completeness and contamination with CheckM2. Every released genome was estimated to be ≥99.99% complete, and contamination estimates were low (mean 0.39%, SD 0.81%; median 0.20%), consistent with the recovery of highly complete genome assemblies. For three genomes, contamination exceeded 5%, the highest at 10.8%. In these cases, the signal derives from the extrachromosomal contigs rather than from a second organism: re-running CheckM2 on the chromosomal contig alone returns contamination below 0.15% for all three, and none showed evidence of a second species in taxonomic screening of the reads.

### Cross-platform validation

Mapping the quality-filtered Illumina read pairs back to the corresponding Nanopore-only assembly provided further evidence of agreement between the two sequencing datasets. Mapping rates were uniformly high: across the 316 screened libraries, the median was 99.56% (mean 97.63%). Seven libraries that fell below 90% (see Fig. 4) were all low-quality duplicate picks of a .1/.2 pair, where the two picks shared one Illumina library. For each discarded pick, the shared Illumina library belongs to its sibling’s genome, which explains the low mapping rate; this reflects a library–genome mismatch, not an assembly error, and none of these seven libraries is in the released set. Across the 296 libraries in the final set the median mapping rate was 99.62% (mean 99.14%; minimum 93.58%). The distribution of mapping rates across the collection is shown in Fig. 4.

**Fig. 4.**
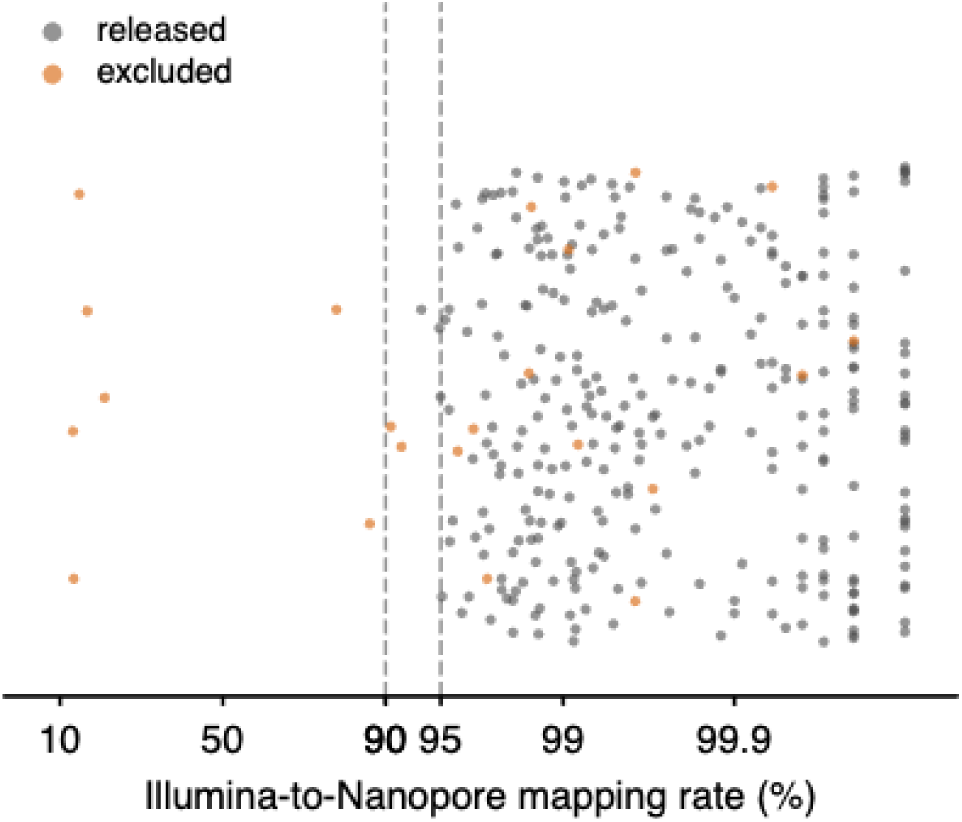
Distribution of Illumina-to-Nanopore mapping rates across the 316 screened libraries. The dashed lines mark the 90% and 95% thresholds, the latter applied in the automatic quality-control gate.

Because the Nanopore sequencing was performed on isolates that had previously been characterised by Illumina sequencing, the expectation was that the two datasets represented the same isolates. As an initial cross-platform identity check, we therefore compared three key epidemiological markers—species, ST and K locus—called by Kleborate independently from the Nanopore-only and Illumina-only assemblies of each library (hybrids excluded to preserve independence between the two platforms). Across the 316 screened libraries, and after normalization of novel-allele (-nLV) ST suffixes, the two platforms agreed on species for 309, on ST for 306 and on K locus for 304. Discordance was most frequent at the K locus, the call most sensitive to assembly fragmentation. Among the 15 libraries discordant at any of the three levels, four were resolved by remediation (INF096, INF186, INF216 and INF294), nine were low-quality duplicate picks (see Library selection and accounting), and two could not be recovered (INF262 and KSB2_5D; see Remediation of flagged libraries).. As a result, the Nanopore-only and Illumina-only assemblies of all 296 released genomes agree on species, ST and K locus.

Concordance of these markers provides a useful identity check in this setting but is not sufficient to establish isolate identity at the whole-genome level. Disagreement at any of the three provides strong evidence of a mismatch between the two datasets, whereas agreement, particularly at the ST and K-locus level, establishes that they represent the same lineage but does not exclude two closely related isolates within that lineage. To test this more stringently, we therefore extended the comparison to the whole genome, comparing the Nanopore-only and Illumina-only assemblies directly at the whole-genome level using estimated ANI (sourmash). For every released library, the Nanopore-only assembly matched the Illumina-only assembly of the same library at an estimated ANI (sourmash) of at least 0.99882. For 278 of the 296 libraries, the Illumina-only assembly of the same library was the closest match to the Nanopore-only assembly among all assemblies in the collection. In the remaining 18 cases, another assembly ranked marginally higher, but it was always from an isolate of the same sequence type and differed by less than 6.5 × 10⁻⁵ ANI. At this degree of genomic similarity, the ANI estimates do not reliably resolve the isolates from one another, making the ordering of these near-identical matches effectively arbitrary.

We also compared the genome-derived calls with the typing previously reported for the same isolate identifiers^3,27,28^ (see Verification of isolate identity). For 285 of the 296 released genomes, species and MLST agree with the earlier typing, and for four of these the K-locus name differs between the Kaptive versions used. For 11 genomes, three to seven of the seven MLST alleles differ, and in four also the species. For these 11, the new Nanopore and Illumina data agree with each other, so the difference does not reflect a platform or assembly problem. The data do not establish at what stage it arose. We release these genomes as new samples and flag them in libraries.tsv.

### Usage notes

This dataset provides a reference resource for studying genome structure, plasmid content, and mobile genetic elements across the *Klebsiella pneumoniae* species complex. It offers a uniformly processed set of 296 clinical and carriage isolate genomes drawn from prospective cohorts in intensive care, geriatric care, and a year-long hospital-wide infection survey, spanning four taxa of the complex, 212 sequence types and 96 capsule loci. Because every isolate is represented by a single chromosomal contig, circularised in most cases, together with any recovered extrachromosomal contigs, the resource supports analyses that short-read assemblies cannot readily address, including plasmid structure and potentially copy number, the chromosomal context of resistance and virulence determinants, and the distribution of insertion sequences and prophages across a diverse clinical collection. The provision of three assemblies per isolate (Nanopore-only, Illumina-only, and hybrid), allows the dataset to be used as a paired long- and short-read benchmark for assembly and polishing, where the two read sets can be treated as independent observations of the same genome. The hybrid assemblies are the primary record and are the appropriate starting point for comparative genomics; the single-platform assemblies are provided for methodological comparison rather than as alternative reference genomes. Eleven genomes (listed in Verification of isolate identity and flagged in libraries.tsv) differ from the typing reported for the same isolate identifiers in earlier studies. Users combining these data with earlier analyses should treat them as new samples and not assume they are the isolates described under those identifiers.

## Data Availability

All data generated in this study are available in a Figshare repository^32^. Nanopore long reads for all 316 libraries and Illumina short reads for the 22 libraries generated here are deposited at SRA under BioProjects PRJEB6891 and PRJNA351909 for the 296 released libraries, and at Figshare for the 20 excluded libraries. Genome assemblies (Nanopore-only, Illumina-only and hybrid), assembly graphs and the two metadata tables are deposited at Figshare. The Illumina short-read data reused in this study were generated previously and are available under their original accessions; these accessions are listed per library in libraries.tsv. Source code and pipeline configurations are available as described in Code Availability.

## Code Availability

All custom code used to generate and process this dataset is openly available on GitHub (https://github.com/kciuchcinski/kaspah-genome-assembly) and archived on Figshare^32^.

## Acknowledgements

We thank Agata Muszyńska (Jagiellonian University Genomics Core Facility) for her work on Nanopore data processing and for feedback on isolates with low sequencing coverage. We are grateful to the clinical and laboratory teams at Alfred Health and Monash University involved in the original collection and characterisation of the KASPAH isolates.

## Author Contributions

Karol Ciuchciński: Data curation, Formal analysis, Methodology, Software, Validation, Visualization, Writing – original draft, Writing – review & editing.

Adriana Klajmon: Investigation, Methodology, Writing – review & editing.

Aleksandra Otwinowska: Investigation, Writing – review & editing.

Jakub Malerczyk: Data curation, Formal analysis, Writing – review & editing.

Jade Leconte: Formal analysis, Validation, Writing – review & editing.

Kelly Wyres: Resources, Writing – review & editing.

Louise Judd: Resources, Investigation, Writing – review & editing.

Adam Jenney: Conceptualization, Resources, Writing – review & editing.

Barbara Maciejewska: Supervision, Writing – review & editing.

Zuzanna Drulis-Kawa: Project administration, Supervision, Resources, Writing – review & editing.

Agata Jarosz: Investigation, Supervision, Resources, Writing – review & editing.

Kathryn E. Holt: Conceptualization, Resources, Writing – review & editing.

Rafal J. Mostowy: Conceptualization, Funding acquisition, Project administration, Supervision, Validation, Writing – original draft, Writing – review & editing.

